# A multiscale occupancy model to estimate intensity of habitat use for social, mobile species with passive acoustic data

**DOI:** 10.64898/2026.12.07.772046

**Authors:** Meghan A. Beatty, Kelly Colegrove, Bobbi J. Estabrook, John D. Boone, Daniela Hedwig, Valerie Stein Foster, Sarah C. Sawyer, Connor M. Wood

## Abstract

Multiscale occupancy models are used to estimate distributions and habitat associations of mobile species that visit sites periodically by separating the probability of occupancy and site use given occupancy at nested temporal or spatial scales. However, the focus of multiscale occupancy models is typically on use and transition probabilities or detection rate, rather than the duration or timing of site use. Further, multiscale occupancy models do not incorporate group size of social species that could affect both state and observation processes. We developed a temporal multiscale occupancy model for social, mobile species that incorporates continuous passive acoustic data to 1) estimate occupancy and the frequency, duration, and timing of site use (collectively, use intensity), 2) account for imperfect detection at fine temporal scales using identified periods of expected site closure, and 3) relate vocal activity rate (a potential index of group size) to use intensity metrics and detection. A challenge of using acoustic data is identifying if a difference in acoustic activity is due to variation in group size or individual vocal activity rate. We therefore include the option to test if group size varies with species vocal activity rate when ancillary count data are available. We evaluated how use intensity may be used to inform conservation decision-making for diverse social, mobile species with two case studies using a bird and a mammal species. We found use intensity metrics were strongly associated with management-relevant habitat features for both species and were suggestive of behaviors driving patterns in resource use. Vocal activity rate was positively associated with human-observed group size for both species. We developed a scalable and transferable multiscale occupancy model using passive acoustic data to evaluate patterns in species site use. The framework includes multiple metrics to compare sites where absence is rare over long timescales, is flexible in how site closure is defined to estimate detection probability, and incorporates vocal activity rate in state and detection models as a proxy for group size. Our results illustrate how use intensity and vocal activity rate can provide insights into complex species-habitat relationships for diverse social, mobile species.

## INTRODUCTION

Understanding occurrence and habitat associations is critical for species-centered conservation. Occupancy modeling is one of the most commonly used methods to gain such insights (MacKenzie 2017). However, for mobile species that are frequently outside of the study area, such as ungulates and canids, occurrence may be biased in single-scale occupancy models at fine spatial and temporal scales (Emmet et al. 2021, DiRenzo et al. 2022). Further, occupancy becomes increasingly uninformative the more aggregated a species is (Estrada and Arroyo 2012). For example, bird species including shorebirds, parrots, and corvids track fluctuating resources in large flocks. Occurrence data may poorly represent group size or density and thus, resource requirements, for these species. Conservation objectives for social, mobile species therefore encourage methods that capture both multiscale patterns in habitat use and group size.

Multiscale occupancy models are used to estimate distributions and habitat associations of wide-ranging animals that visit sites periodically, by separating the probability of occupancy, and site use given occupancy, at nested temporal or spatial scales (Nichols et al. 2008, DiRenzo et al. 2022, Valente et al. 2024). Multiscale occupancy models have been expanded to incorporate spatial dependence (Aing et al. 2011, Mordecai et al. 2011), dynamic occupancy (Green et al. 2019, Martel et al. 2021, Shepta et al. 2026), staggered arrival and departure (Kendall et al. 2013), and continuous-time detection processes (Emmet et al. 2021). However, models have largely focused on use and transition probabilities or detection rate rather than the duration or within-survey timing of use. An understanding of the duration and timing of species site use could be used to inform seasonal management activities (e.g., timing site access restrictions) and identify subtle impacts of disturbance (e.g., a switch in the timing of site use) (e.g., Sawyer et al. 2009, Bunkley et al. 2015). In addition, multiscale occupancy models do not acknowledge differences in group size, common in social species. Yet, group size may influence both intensity of site use and detection probability (Royle and Nichols 2003, Hayes and Monfils 2015). Continuous observation of groups, including an understanding of relative group size, could be used to elucidate nuanced species-habitat relationships for social, mobile species. However, such data are often challenging to collect.

Passive acoustic monitoring (PAM) is a flexible tool for monitoring acoustically active species (Sugai et al. 2019). PAM appears well-suited to meet the challenges of monitoring social, mobile species (Nandintsetseg et al. 2019, Teitelbaum and Mueller 2019). However, a notable challenge with using acoustic data for mobile species is the lack of an easily identifiable time of site closure (i.e., when the species is known to be present and available to be detected), typically used to estimate detection probability and avoid bias in estimated use and occupancy (Rota et al. 2009, Erickson-Harris et al. 2025). In addition, PAM obscures whether differences in acoustic activity are due to variation in group size or individual vocal activity rate, which has important implications for conservation planning. Vocal activity rate (i.e., acoustic observations per sampling period) may predict group size (Thompson et al. 2010, Pérez-Granados et al. 2019), but the relationship can be weak for gregarious species (Fernandez et al. 2017, Navine et al. 2024).

We built a readily transferable, PAM-based, and thus scalable approach to evaluate patterns in site use for social, mobile species. We developed a temporal multiscale occupancy model (hereafter: use intensity model) that incorporates continuous passive acoustic data to 1) estimate occupancy and the frequency, duration, and timing of site use, 2) account for imperfect detection at fine temporal scales using identified periods of expected site closure, and 3) relate vocal activity rate to use intensity metrics, detection, and ancillary count data, if available (Figure 1). We begin by defining the model and then evaluate how use intensity may be used to inform conservation decision-making with case studies using a bird and mammal species.

**Figure 1.**
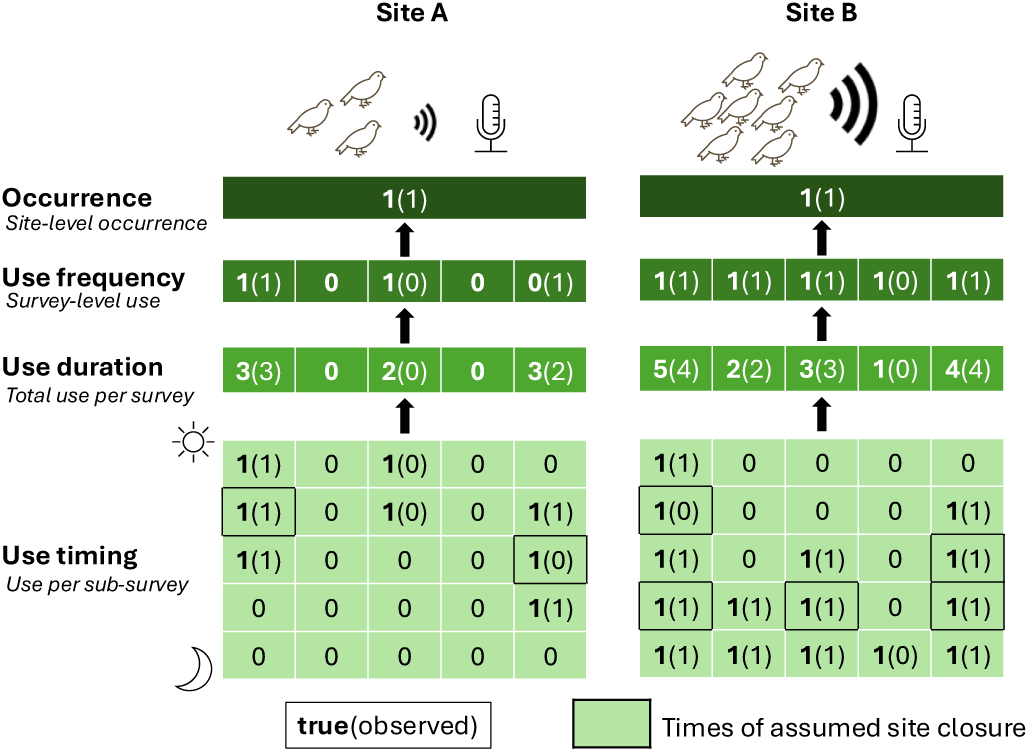
The data structure used to estimate species site occupancy, frequency, duration, and timing of use, as well as detection probability, with passive acoustic data. True states are in bold and observed states are in parentheses. States with no use are assumed to be observed perfectly. Sub-surveys with expected site closure are used to estimate detection probability and are identified by proximity to sub-surveys with confirmed detections. Sites with larger group sizes are expected to have a greater site-level vocal activity rate and therefore greater detection probability.

## METHODS

### Use intensity model

We developed the use intensity model with a Bayesian state-space modeling approach to estimate species occupancy as well as the frequency, duration, and timing of species site use, and detection probability. The hierarchical model includes the option to relate use intensity metrics and detection to vocal activity rate, a potential proxy for group size. We designed the model with the expectation that continuous recordings collected via PAM are divided into discrete surveys during which a species may move into or out of a site (e.g., 1-day surveys), and sub-surveys at finer temporal scales where closure is assumed (e.g., 20-min sub-surveys).

The first two levels of the model follow a typical multiscale occupancy framework (Nichols et al. 2008, Mordecai et al. 2011). To estimate site occupancy, we assume the occurrence, *z*, of a species at site *i* comes from a Bernoulli distribution: *z_i_*∼Berounilli(*ψ_i_*), where *z_i_* is the latent binary state indicating if the species occurs at a site and *ψ_i_* is probability of occupancy. We define frequency as the probability that a site is used during a survey. To estimate frequency, we assume that use, *w*, by a species at site *i* during survey *j* comes from a Bernoulli distribution: *w_ij_*∼ Bernoulli(*z_i_θ_ij_*), where *w_ij_* is the latent binary state indicating if the site was used and *θ_ij_* is frequency, the probability of site use. If the site is not occupied (*z_i_* = 0) then the site must also not be used (*w_ij_* = 0). The sum of *w_ij_* is therefore the total site use during the study. Specifically, *z_i_* describes whether the site was used at least once during the study, whereas *w_ij_* described whether the site was used during a given survey. However, use can be temporally autocorrelated. We therefore include whether the species was present in the previous survey (*w_i_*_(*j*−1)_) as a covariate when modeling *θ_ij_*. Assuming we have no knowledge of site use prior to the first survey, we model the first survey and subsequent surveys separately. For the first survey, we model *θ_i_*_1_ without including temporal dependence.

We define duration as the number of sub-surveys with site use during a survey. To estimate duration, we divide a survey *j* into sub-survey *k*. We assume sites were used for an expected number of sub-surveys per survey, *λ′_ij_*, such that, *N_ij_*∼ Poisson(*λ′_ij_*), in which *N_ij_* is the

latent number of sub-surveys where the species used the site (i.e., the duration of use per survey). We define *λ′_ij_* as: *λ′_ij_* = *w_ij_λ_ij_*, where *λ_ij_*, the expected duration if the species used the site, is multiplied by the binary value *w_ij_*, such that duration is zero if the species does not use the site. Given the true duration *N_ij_*, the observed number of sub-surveys with use, *y_ij_*, is modeled as: *y_ij_*∼Binomial(*N_ij_*, *p_i_*), where *p_i_* is the probability of detecting a species at a site if present during a sub-survey. We assume detection *t* of a species during sub-survey *k* comes from a Bernoulli distribution: *t_ik_*∼ Bernoulli(*p_i_*). In cases where species occupy a site but are frequently unavailable to be detected (as would be the case for many mobile species), sub-surveys with short temporal windows where closure is assumed can be used to estimate detection probability (Rota et al. 2009, MacKenzie 2017). We build detection history *t_ik_* by selecting sub-surveys where site closure is expected. We identify periods of site closure using proximity to a sub-survey where a species was detected. In other words, we assume the species is using a site, and is therefore available for detection, if the site was used in a preceding and/or following sub-survey (Figure 1). We illustrate in greater detail how to build detection histories using sub-surveys with acoustic data in our case studies below.

We define timing as the proportion of sub-surveys with species site use that occur during a focal time window of a survey (e.g., 0600 – 0900). To estimate timing, we assume species site use occurs during a focal time window with probability *π_ij_*, such that, *x_ij_*∼Binomial(*y_ij_*, *π_ij_*), where *x_ij_* is the observed number of sub-surveys where the species is present during the focal time window and *π_ij_* represents the proportion of sub-surveys with detections that occur during a focal time window. Critically, we assume that detection probability does not vary within a survey *j*, and therefore the observed proportion of site use detected during the focal time window reflects total proportional use.

We calculate vocal activity rate, *v_i_*, as the maximum number of acoustic observations within a sub-survey at site *i*. We used the maximum vocal activity rate, rather than an average, as it may be a less variable proxy of group size for gregarious species (Hutschenreiter et al. 2024). In addition, we expected the maximum to be the least biased option for calculating vocal activity rate without estimating detection probability at the level of an individual species acoustic observation (e.g., a 3 s audio clip). We include vocal activity rate as a predictor for frequency, duration, and timing of site use. We also include vocal activity rate as a predictor of detection, assuming more acoustically active or larger groups are easier to detect. See case studies below for examples.

Thus, four data matrices are supplied as inputs to the use intensity framework, all acquired from passive acoustic data: 1) *y_ij_*, a site by survey matrix of the observed number of sub-surveys when the species was detected, 2) *t_ik_*, a site by sub-survey detection matrix, 3) *x_ij_*, a site by survey matrix of the observed number of sub-surveys when the species was detected during a focal time window (*x_ij_* ≤ *y_ij_* always), and 4) *v_i_*, a site-level vector of maximum vocal activity rate. Optionally, if paired count and acoustic data are available, they can be used to assess if vocal activity rate is an effective index of group size. We assume sites have an expected group size, *η*, such that, *g*∼Poisson(*η*), where *g* is the observed species group size.

### Case studies

Additional details for all sections below can be found in Appendix S1.

#### Study species

The Pinyon Jay (*Gymnorhinus cyanocephalus;* hereafter: jay) is a social corvid species of conservation concern that inhabits pinyon-juniper and other coniferous woodlands across the Intermountain West region of the United States and northern Baja California, Mexico (Boone et al 2021, Johnson and Balda 2020). Flocks of hundreds of jays nest and roost colonially and regularly travel several km each day to forage and cache seeds (Balda and Bateman 1971, Marzluff and Balda 1992).

The African forest elephant (*Loxodonta cyclotis*; hereafter: forest elephant) is a highly social, forest-adapted proboscidean that inhabits the dense tropical forests of Central and West Africa (Blake 2002, Turkalo 2013). Forest elephant home ranges can span tens to hundreds of square kilometers (Blake et al. 2008). Groups average 5 individuals (range from 1 to 10; Meier et al. 2023), but aggregations can be unusually large at forest clearings which function as social and ecological hubs (Turkalo et al. 2013, Fishlock and Lee 2013).

#### Passive acoustic monitoring and data processing

For jays, we deployed 49 autonomous recording units (ARUs; SwiftOne recorder, Cornell K. Lisa Yang Center for Conservation Bioacoustics) between August-October 2024 and February-June 2025 in Nevada, Arizona, New Mexico, and California, USA in plots where human-observer counts occurred (Figure S1a). We extracted high-confidence jay predictions from the raw acoustic data using the BirdNET algorithm (v2.4; freely available at: https://github.com/kahst/BirdNET-Analyzer) (Kahl et al. 2021).

For forest elephants, the acoustic data used to calculate use intensity metrics were collected as part of an ongoing landscape-scale PAM array consisting of 50 ARUs (Swift Recorder; Cornell K. Lisa Yang Center for Conservation Bioacoustics), deployed across approximately 1,250 km² of Nouabalé-Ndoki National Park in the Republic of the Congo and adjacent forests managed by the "Congolaise Industrielle des Bois (CIB), a forestry subsidiary of Olam Agri" (Figure S1b). We used acoustic data from two recording periods in the dry season (December – February) in 2022-2023 and 2023-2024. Forest elephant rumbles (a low-frequency tonal vocalization) were extracted from the continuous recordings using a feature-based automated detector (Keen et al. 2017). All acoustic observations were manually verified by visually inspecting spectrograms.

#### Paired human observer count data and acoustic data

We used 32 paired count and passive acoustic surveys to test the relationship between the number of jays counted by human observers and vocal activity rate. We calculated the group size of jays associated with each ARU using counts collected in standardized human observer surveys in 2.5 km^2^ plots that also contained an ARU. We used only the maximum count per plot from across 1-3 surveys (as noted above, greater detail is available in Appendix S1). Paired vocal activity rate, the maximum number of jay acoustic observations (3 s audio clips) per recording hour, was calculated from the three ARU recording days closest to the day of the count survey.

We used 61 paired count and passive acoustic surveys to test the relationship between the number of forest elephants counted by human observers and vocal activity rate. Acoustic data paired with human observer counts were collected during the dry season of January–March 2002 in the Dzanga Bai forest clearing in the Dzanga-Sangha Protected Areas in the Central African Republic. Observers counted forest elephants in the clearing every 30 min during daylight hours from a 10 m-high observation platform. Acoustic data were collected concurrently using an array of ARUs sensitive to low-frequency forest elephant calls (see Thompson et al. 2010 for details). Acoustic data were divided into 20-min sampling periods, including 10 min before and 10 min after the start of each human observer count. Vocal activity rate was therefore the number of calls detected per 20-min sampling period. To increase independence between observations, which all occurred at the same site, we only included the maximum elephant count per day.

#### Construction of observation matrices

To calculate use intensity metrics, we used 35 sites with 20-day recordings for jays (i.e., 35 ARU locations sampled once) and 62 sites with 20-day recordings for forest elephants (i.e., 44 ARU locations, 18 sampled twice). We only included sites with at least 20 survey days recorded at the full sampling effort. The full sampling effort was 16, 1-hr sub-surveys for jays (16 hours of recording per survey day) and 72, 20-min sub-surveys for forest elephants (24 hours of recording per day). If a site was recorded for longer than 20 days, we used the first 20 days.

We filled the observation matrix *y_ij_* by calculating the total number of sub-surveys per survey day *j* where the species was detected. Each observation in *y_ij_* therefore ranged between 0 and 16 sub-surveys for jays and 0 and 72 sub-surveys for forest elephants. For jays, because not all acoustic observations were manually verified, we only counted a sub-survey as having jay use if there were at least three jay acoustic observations (i.e., 3, 3-s audio clips) during the 1-hr sub-survey. Our intent was to reduce the possibility of false positives inflating estimated site use.

To construct the observation matrix *x_ij_* we subset *y_ij_* based on focal time periods identified for each species. For jays, we calculated *x_ij_* as the number of sub-surveys with detections that occurred between 0500 and 0800 to target potential roosting habitat or sites visited early in the day. For forest elephants, we calculated *x_ij_* as the number of sub-surveys that occurred at night (i.e., 1800 – 0600) because nighttime calling can be an indicator of perceived threat (Wrege et al. 2010, Verahrami et al. 2025).

We used different approaches to create the detection matrix *t_ik_* for the two species. For jays, we randomly selected up to 15, 1-hr sub-surveys per site where both the preceding and subsequent sub-survey had a jay detection. We assumed if a jay was present during the first hour and last hour of a 3-hr interval, they were also likely present and available for detection during the hour in-between. For forest elephants, we randomly selected up to 15, 20-min sub-surveys per site where an elephant was detected in the preceding sub-survey. We used a less stringent assumption of presumed closure for forest elephants because it was rare to have a detection in both the first and last 20 min of a 60-min interval. A forest elephant cannot depart the detection radius of an ARU as fast as a jay can. Telemetry data indicate that forest elephants in the study area travel at an average speed of less than 1 km per hour (pers. comm. Angela Brennen, Save the Elephants). We therefore assumed that if a forest elephant was detected during a 20-min interval, it was fair to assume they were likely still in the ARU detection range (∼ 500 m, in review, D. Hedwig) in the following 20-min interval. However, we acknowledge it is possible we are negatively biasing detection estimates by including sub-surveys when the species was assumed present but was truly absent. Not all sites had 15 sub-surveys that met the above criteria for each species. Because we used a Bayesian approach, in cases where the detection history was incomplete or absent, such as when the species was never detected at a site, missing values are imputed.

We calculated v*_i_*, vocal activity rate, as the maximum number of acoustic observations for each species within a single sub-survey at a given site during the 20-day sampling period. We chose the maximum because both species can be silent, even in large groups, and therefore maximum acoustic observations may better reflect maximum group size than an average. For jays, we expected that a group periodically visiting a site was typically the same flock, but possibly different sized subsets of the flock. For elephants, it is likely that different groups passed through the site over time. However, because vocal activity rate is the maximum number of acoustic observations per a single sub-survey, we expect vocal activity rate to reflect the maximum group size during that short interval.

#### Analysis

We modeled *ψ_i_*, *θ_ij_*, *λ_ij_*, *π_i_*, and *p_i_* as a function of site- and survey-level covariates and vocal activity rate:

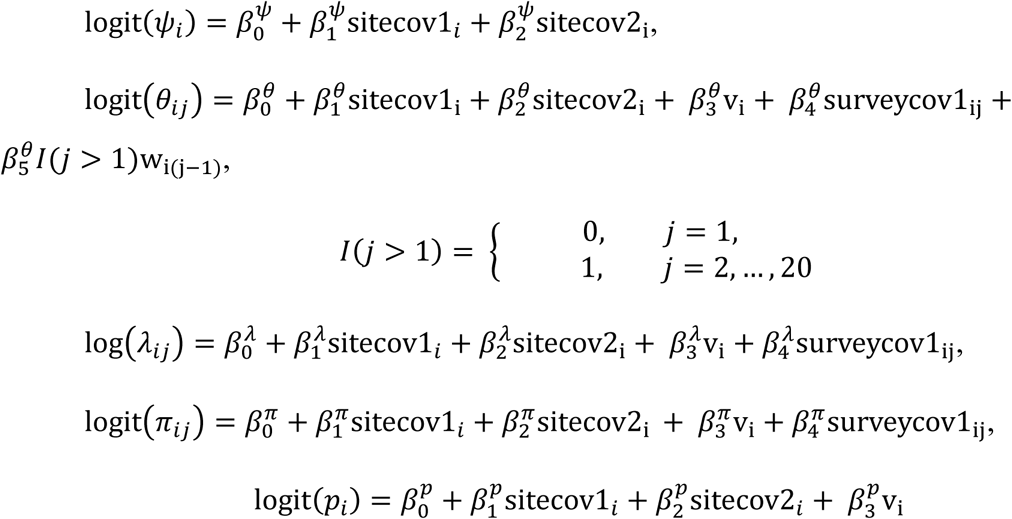

In all models, *β*_0_ are intercepts, *β*_1_ and *β*_2_ describe the effect of site-level covariates, *β*_3_ describes the effect of vocal activity rate, and *β*_4_ describes the effect of a survey-level covariate. For *θ*, 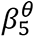 describes the effect of whether the species used the site in previous survey (*w_i_*_(*j*−1)_). We centered and scaled continuous covariates. However, for vocal activity rate, we only centered and scaled *v_i_*> 0, such that if the *v_i_* = 0 (i.e., the species was absent) the effect is removed.

For jays, intercepts were fixed, site covariates were the percent pinyon-juniper cover within 300 m and season (fall or spring), and the survey-level covariate was maximum daily temperature. For forest elephants, *β*_0_ are random site-level intercepts because some sites were surveyed twice between years. Site covariates were distance to the nearest mainstem river and year of deployment (2022-23 or 2023-24), and the survey-level covariate was maximum daily temperature. We used U(0,1) priors for fixed intercepts for *ψ*, *θ*, *π*, and *p*, and U(0, *k*_max_) for *λ*. We modeled random intercepts by specifying hyperpriors drawn from a normal distribution, N(μ, σ^2^) where μ ∼ N(0, 100) and σ ∼ U(0, 10). For the remaining parameters, we used N(0, 100) priors.

We modeled observed group size *η* from observations *m* of paired count and acoustic data as: 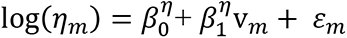, where 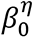 is a fixed intercept and 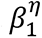 describes the effect of vocal activity rate measured during observation *m* on group size. We account for overdispersion by estimating a random effect *ε_m_* for each observation where extra residuals are modeled as *ε_m_*∼N(0, *σ*^2^) and σ ∼ U(0, 10). We report 95% credible intervals (CRI) and probability of direction (pd) to interpret parameter effects and their uncertainty (Makowski et al. 2019). See Appendix S1 for model implementation.

## RESULTS

### Pinyon Jay

Estimated mean jay occupancy was 0.94 (95% CRI [0.77, 1.00]). Only 4 of 35 sites were naïvely unoccupied. Occupancy weakly declined with increasing pinyon-juniper cover (Table 1). Estimated mean frequency of site use was 0.53 (95% CRI [0.36, 0.70]). Frequency of site use was unrelated to pinyon-juniper cover, declined with maximum temperature, was lower in the spring, and increased with vocal activity rate (Table 1; Figure 2a). Estimated mean duration of site use per day was 3.14 hr (95% CRI [2.53, 3.85]). Duration of site use declined with pinyon-juniper cover, increased with maximum temperature and vocal activity rate, and was greater in the spring (Table 1, Figure 2a). Estimated mean proportion of site use that occurred before 0800 was 0.53 (95% CRI [0.46, 0.60]). Proportion of morning site use declined with pinyon-juniper cover and vocal activity rate and was lower in the spring (Table 1, Figure 2a). Estimated mean detection probability was 0.61 (95% CRI [0.52, 0.70]). Detection probability increased with pinyon-juniper cover and was greater in the spring (Table 1, Figure 2a). We tested vocal activity rate as a predictor for jay detection probability, but we ultimately removed it as we could not achieve an appropriate effective sample size. When vocal activity rate was included in the detection model, it did not change the direction of the relationships in the other model coefficients. Sites that jays visited more frequently were also where jays tended to spend the most time and had higher vocal activity rates (Figure 3a). The number of jays counted increased with vocal activity rate (*β* =2.25, 95% CRI [1.10, 3.69]; pd = 1) (Figure 4a).

**Figure 2.**
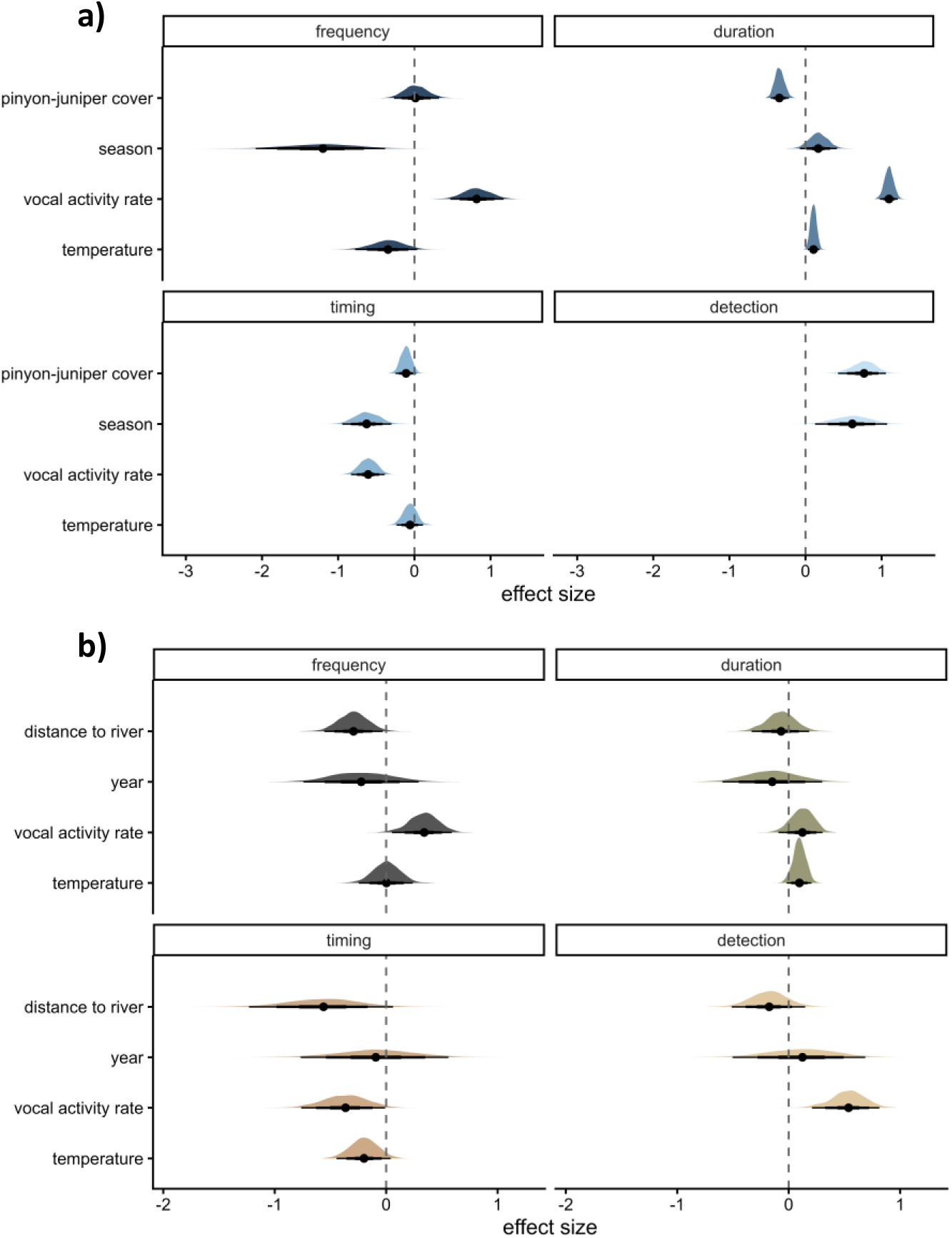
Effect sizes of covariates on occupancy, frequency, duration, and timing of a) Pinyon Jay and b) African forest elephant site use and detection probability, assessed via passive acoustic monitoring. Colors reflect full posterior distributions, points depict the means, and black lines depict 95% credible intervals

**Figure 3.**
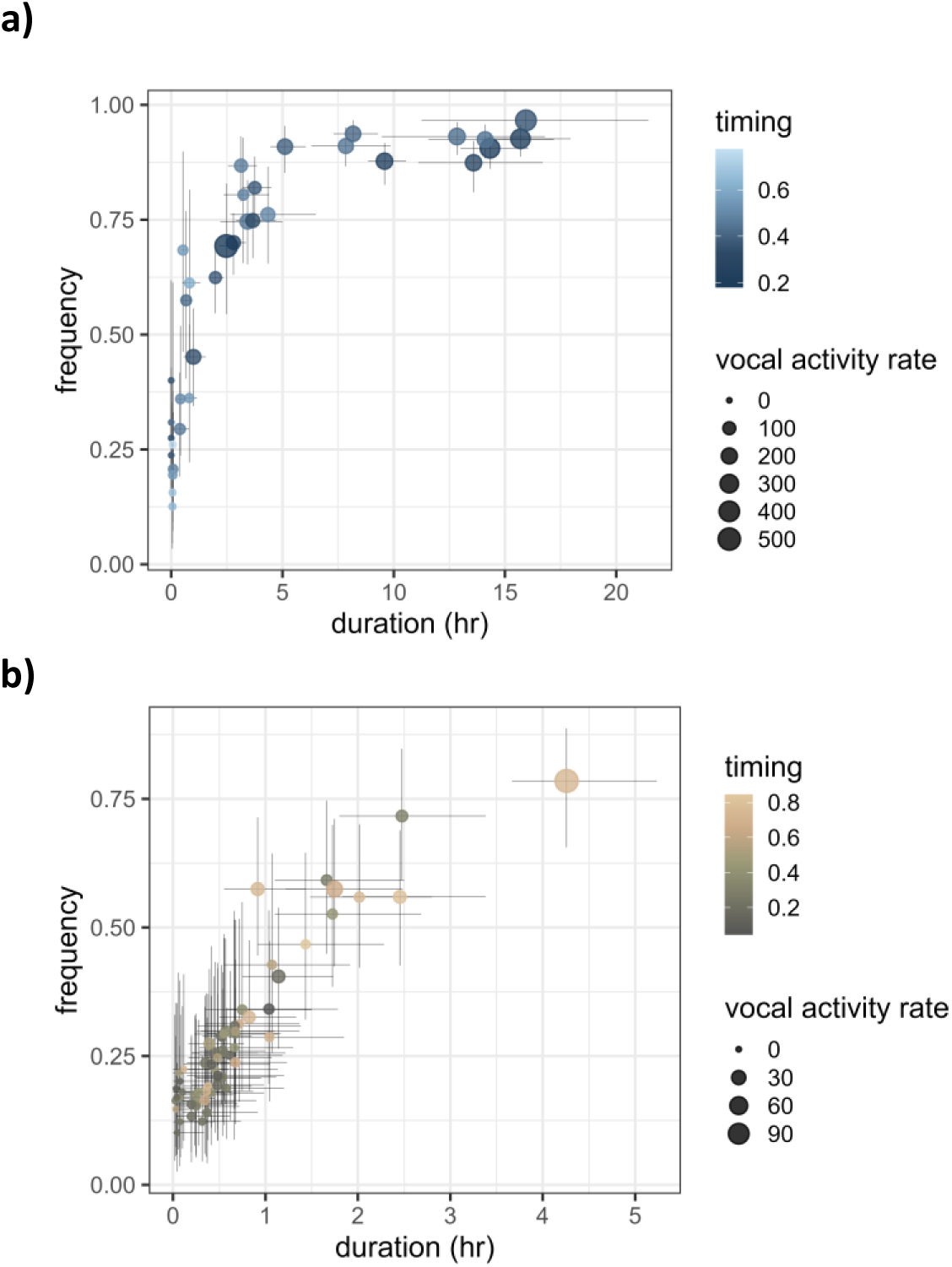
Site use intensity of a) Pinyon Jays and b) African forest elephants. Points reflect information collected at one site and error bars depict 95% credible intervals. Frequency is the probability that a site is used per survey day. Duration is the time that a site was used per survey day. Points are colored by timing, the proportion of site use during a given time window (morning for jays vs nighttime for forest elephants). Points are sized by observed vocal activity rate, the maximum number of acoustic observations per sub-survey.

**Figure 4.**
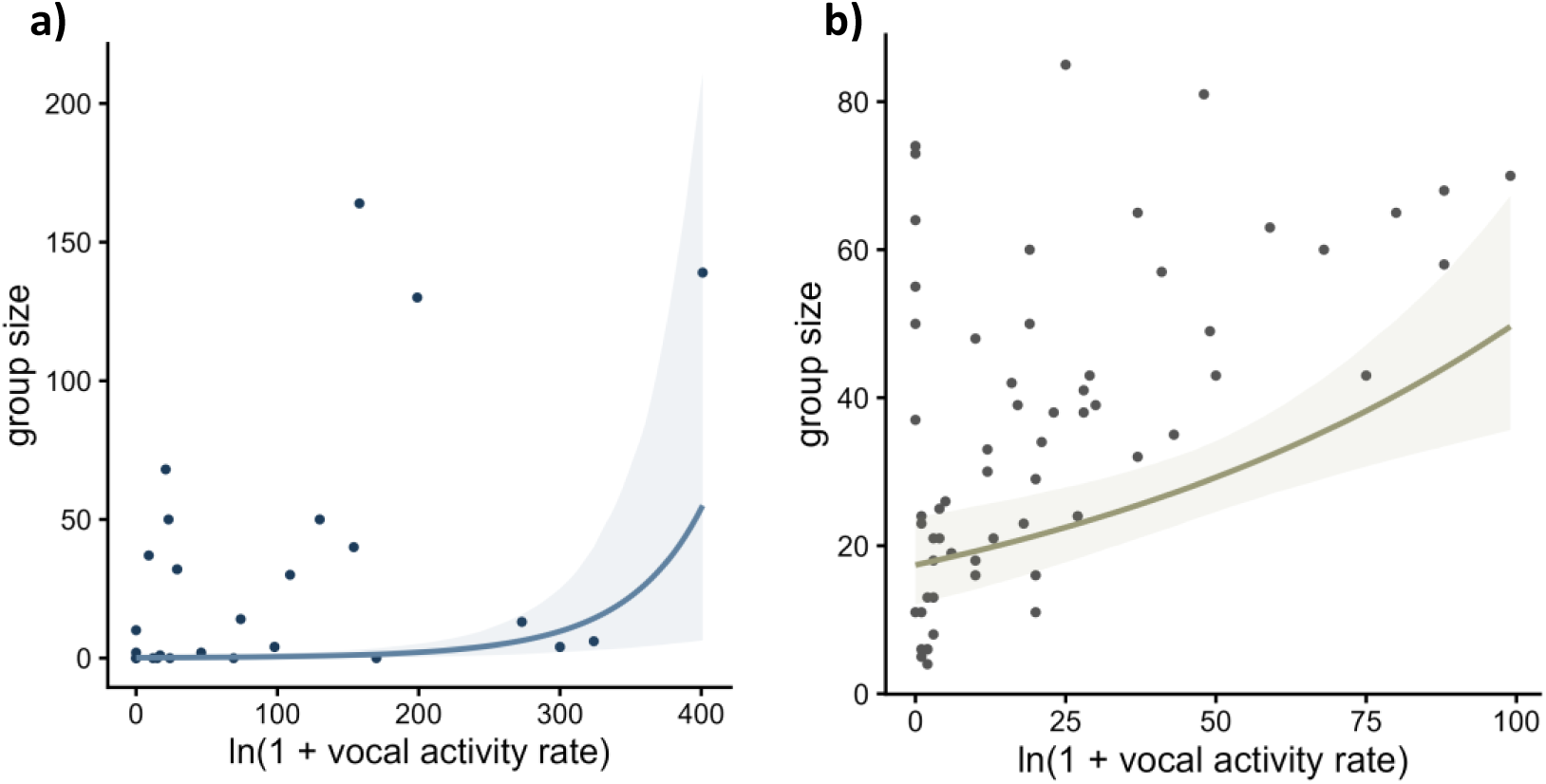
The relationship between a) Pinyon Jay and b) African forest elephant observed group size and species vocal activity rate (the maximum number of acoustic observations per sub-survey). Points are the observations and shading depicts 95% credible intervals.

**Table 1.** Parameter estimates describing the effect of covariates on occupancy, frequency, duration, and timing of species site use and detection probability.

| Species | Response | Covariate | Parameter | Mean | <sup>1</sup>LCRI | <sup>1</sup>UCRI | <sup>2</sup>pd |
|---|---|---|---|---|---|---|---|
| Pinyon Jay | occupancy | pinyon-juniper | *β*<sub>1</sub><sup>*ψ*</sup> | -0.62 | -1.93 | 0.51 | 0.85 |
|  |  | season | *β*<sub>2</sub><sup>*ψ*</sup> | -1.33 | -4.48 | 1.16 | 0.83 |
|  | frequency | pinyon-juniper | *β*<sub>1</sub><sup>*θ*</sup> | 0.02 | -0.27 | 0.32 | 0.54 |
|  |  | season | *β*<sub>2</sub><sup>*θ*</sup> | -1.21 | -2.08 | -0.38 | 1 |
|  |  | vocal activity rate | *β*<sub>3</sub><sup>*θ*</sup> | 0.82 | 0.47 | 1.17 | 1 |
|  |  | temperature | *β*<sub>4</sub><sup>*θ*</sup> | -0.35 | -0.78 | 0.04 | 0.96 |
|  | duration | pinyon-juniper | *β*<sub>1</sub><sup>*λ*</sup> | -0.34 | -0.46 | -0.22 | 1 |
|  |  | season | *β*<sub>2</sub><sup>*λ*</sup> | 0.17 | -0.07 | 0.41 | 0.91 |
|  |  | vocal activity rate | *β*<sub>3</sub><sup>*λ*</sup> | 1.10 | 0.98 | 1.21 | 1 |
|  |  | temperature | *β*<sub>4</sub><sup>*λ*</sup> | 0.11 | 0.03 | 0.18 | 1 |
|  | timing | pinyon-juniper | *β*<sub>1</sub><sup>*π*</sup> | -0.11 | -0.25 | 0.02 | 0.94 |
|  |  | season | *β*<sub>2</sub><sup>*π*</sup> | -0.62 | -0.95 | -0.3 | 1 |
|  |  | vocal activity rate | *β*<sub>3</sub><sup>*π*</sup> | -0.61 | -0.83 | -0.39 | 1 |
|  |  | temperature | *β*<sub>4</sub><sup>*π*</sup> | -0.06 | -0.23 | 0.11 | 0.75 |
|  | detection | pinyon-juniper | *β*<sub>1</sub><sup>*p*</sup> | 0.76 | 0.43 | 1.06 | 1 |
|  |  | season | *β*<sub>2</sub><sup>*p*</sup> | 0.61 | 0.13 | 1.07 | 0.99 |
| African forest elephant | occupancy | river distance | *β*<sub>1</sub><sup>*ψ*</sup> | 0.25 | -6.00 | 7.65 | 0.51 |
|  |  | year | *β*<sub>2</sub><sup>*ψ*</sup> | -0.83 | -14.43 | 18.54 | 0.62 |
|  | frequency | river distance | *β*<sub>1</sub><sup>*θ*</sup> | -0.29 | -0.55 | -0.03 | 0.99 |
|  |  | year | *β*<sub>2</sub><sup>*θ*</sup> | -0.22 | -0.74 | 0.29 | 0.79 |
|  |  | vocal activity rate | *β*<sub>3</sub><sup>*θ*</sup> | 0.33 | 0.05 | 0.59 | 0.99 |
|  |  | temperature | *β*<sub>4</sub><sup>*θ*</sup> | 0.00 | -0.25 | 0.24 | 0.51 |
|  | duration | river distance | *β*<sub>1</sub><sup>*λ*</sup> | -0.07 | -0.33 | 0.18 | 0.71 |
|  |  | year | *β*<sub>2</sub><sup>*λ*</sup> | -0.15 | -0.59 | 0.30 | 0.75 |
|  |  | vocal activity rate | *β*<sub>3</sub><sup>*λ*</sup> | 0.12 | -0.09 | 0.30 | 0.87 |
|  |  | temperature | *β*<sub>4</sub><sup>*λ*</sup> | 0.10 | -0.02 | 0.20 | 0.95 |
|  | timing | river distance | *β*<sub>1</sub><sup>*π*</sup> | -0.57 | -1.23 | 0.06 | 0.96 |
|  |  | year | *β*<sub>2</sub><sup>*π*</sup> | -0.09 | -0.77 | 0.56 | 0.6 |
|  |  | vocal activity rate | *β*<sub>3</sub><sup>*π*</sup> | -0.37 | -0.76 | -0.01 | 0.98 |
|  |  | temperature | *β*<sub>4</sub><sup>*π*</sup> | -0.20 | -0.44 | 0.04 | 0.95 |
|  | detection | river distance | *β*<sub>1</sub><sup>*p*</sup> | -0.18 | -0.51 | 0.15 | 0.87 |
|  |  | year | *β*<sub>2</sub><sup>*p*</sup> | 0.11 | -0.50 | 0.69 | 0.65 |
|  |  | vocal activity rate | *β*<sub>3</sub><sup>*p*</sup> | 0.53 | 0.21 | 0.81 | 1 |

<sup>**1**</sup>LCRI and UCRI describe the lower and upper 95% credible intervals, respectively
<sup>2</sup>pd is the probability of direction

### African forest elephant

Estimated mean forest elephant occupancy was >0.99 (95% CRI [0.96, 1.00]). Only 11 of 62 sites were naïvely unoccupied and effects of covariates were poorly estimated (Table 1). Estimated mean frequency of site use was 0.20 (95% CRI [0.15, 0.26]). Frequency of site use declined with distance to nearest mainstem river, increased with vocal activity rate, and weakly differed between years (Table 1; Figure 2b). Estimated mean duration of site use per day was 6.90, 20-min sub-surveys (i.e., ∼2.3 hrs) (95% CRI [5.07, 9.48]). Duration of site use increased weakly with maximum temperature and vocal activity rate (Table 1, Figure 2b). Estimated mean proportion of site use that occurred at night (i.e., timing) was 0.37 (95% CRI [0.23, 0.52]). Proportion of nighttime site use declined with distance to nearest mainstem river, maximum temperature, and vocal activity rate (Table 1, Figure 2b). Estimated mean detection probability was 0.21 (95% CRI [0.15, 0.28]). Detection probability increased with vocal activity rate and declined weakly with distance to nearest mainstem river (Table 1, Figure 2b). Sites that elephants visited more frequently were also where elephants tended to spend the most time and had higher vocal activity rates (Figure 3b). The number of forest elephants counted increased with vocal activity rate (*β* = 0.32, 95% CRI [0.15, 0.50]; pd = 1) (Figure 4b).

## DISCUSSION

We developed a novel multiscale occupancy model that uses continuous passive acoustic data to estimate the frequency, duration, and timing of species site use (collectively: use intensity) (Figure 1). We created a transferable framework that is 1) flexible in how site closure is defined to estimate detection probability, 2) estimates timing and duration of site use at fine temporal resolutions, and 3) incorporates vocal activity rate as a predictor in both state and detection models as a proxy for group size. In two case studies, use intensity provided insights on behavior and habitat associations of two disparate social, mobile species of conservation concern. We discuss how use intensity can be used to inform conservation decision-making and considerations in applying this approach to other systems.

Temporal patterns in species site use can be used to inform habitat evaluations and local management decisions by identifying parts of the landscape or home range where groups spend the most time. As in species distribution maps (Elith and Leathwick 2009), use intensity or its dimensions could be visualized across a landscape using extrapolated relationships to environmental covariates or directly at ARU locations. ARU arrays can be deployed at different spatial extents and densities depending on management information needs. Localized yet high-density arrays could be used to plan the configuration, intensity, and timing, of management activities (Gustafson et al. 2025). For example, tree removal is a common land management activity within pinyon-juniper woodlands that may affect jay distribution and abundance. The relationship between jay use intensity metrics and pinyon-juniper cover estimated across the annual cycle could be used to guide timing and placement of treatments.

Sites with high use intensity may be biased toward certain behavior types, depending on species life history traits. At first glance, our results appear to differ from others who found positive associations between jays and pinyon-juniper cover (Johnson et al. 2016, Van Lanen et al. 2023, 2024). However, jay behaviors are associated with different levels of pinyon-juniper cover. Boone et al. (2021) found that jay foraging and caching typically occurred in areas with less tree cover compared to nesting sites. Thus, jay use intensity as measured in our study may be biased to value foraging and caching areas. More broadly, use intensity can inform habitat management for group foragers that move great distances by enabling comparison between sites where absence is rare over long temporal scales.

Use intensity can identify complex species-habitat relationships, including fear-based behavioral modulation. For forest elephants, frequent visits indicate that sites closer to a mainstem river were important during the dry season. This is further emphasized by a greater proportion of nighttime use closer to mainstem rivers, suggesting forest elephants visited these sites despite perceived high risk, presumably due to human activity (e.g., poaching) (Gaynor et al. 2018, Swider 2023). Our results agree with Verahrami et al. (2025) who found that gunshots (i.e., risk) were positively related to the proportion of elephant calling occurring at night. However, they did not find a relationship between the proportion of nighttime calling and distance to mainstem river (Verahrami et al. 2025), possibly due to site-level differences in poaching pressure or because their study included both wet and dry seasons. Use intensity could lead to a deeper understanding of how forest elephants, and other social, mobile species, meet their resource needs in an environment of escalating human pressure.

A precise, acoustically-derived index of species abundance is desirable, but is challenging for species that do not have consistent call rates (Marques et al. 2013, Pérez-Granados and Traba 2021). We found that group size was positively related to vocal activity rate for both jays and forest elephants, but the model struggled when large groups of elephants were quiet and when small groups of jays were especially active (Figure 4). Individual call rates can vary over space and time (e.g., Gil et al. 2015) and with changes in behavior (Hutschenreiter et al. 2024). For example, during predation events jays will mob and call at predators (Marzluff and Balda 1992) and elephants will use rumbles for social coordination within and among groups (Poole 2011, Hedwig et al. 2021, Hedwig and Kohlberg 2024). In cases where variability in call rates are expected, it may be helpful to test different vocal activity indices (Hutschenreiter et al. 2024).

We found that vocal activity rate was a predictor of several use intensity metrics for both case study species. Assuming vocal activity rate is a strong predictor of group size, associations between vocal activity rate and use intensity could occur for several reasons for social species. Many group foragers track ephemeral resources, such as seasonally available fruits for elephants (Blake and Fay 1997, Morgan and Lee 2007). Ephemeral resources could result in a relationship between frequency of site use and group size that depends on the availability of the resource.

Indeed, larger groups may have shorter durations at high-quality foraging sites than small groups if the rate of resource depletion increases with the number of individuals. Given that acoustic data will inherently include the number of acoustic observations, we recommend pairing use intensity with vocal activity rate when comparing sites of social species.

## PERSPECTIVES AND APPLICATIONS

Our model of use intensity imposes no restrictions on site entry and exit beyond the user-defined length of surveys and sub-surveys, allowing application to a diversity of use cases (see Erickson-Harris et al. (2025) for a quantitative approach to defining the closure period for nomadic species). However, such flexibility requires constructing a sampling design based on species-specific knowledge. For instance, we assumed if a jay was detected in the hour preceding and following a focal hour, it was there in the focal hour. However, to have a focal hour with detections in the hours preceding and following was rare for forest elephants, requiring a different structure of sub-surveys. Poor specification of sub-surveys for building detection matrices could negatively bias detection probability during times of true absence, and result in an overestimate of occupancy and use. However, assuming bias in estimates is random across sites, comparison of relative use intensity is still helpful.

Our model relating counts to vocal activity rate is one of the simplest ways to relate group size to acoustic data (Marques et al. 2013, Pérez-Granados and Traba 2021). Adding environmental covariates would provide stronger understanding of where the relationship is weakest. For instance, large flocks of jays near nesting sites are frequently quiet to avoid attracting predators (Marzluff and Balda 1992). Accounting for imperfect detection of human observer counts could also reduce uncertainty in relationships. Without ancillary count data it would be challenging to interpret observed relationships between frequency, duration, and timing of use and vocal activity rate. However, regardless of whether vocal activity rate is related to group size, vocal activity rate is useful in the detection model, as sites that differ in vocal activity are expected to differ in detection probability (Wood et al. 2021).

Our model of use intensity could be extended to a dynamic framework (Shepta et al. 2026), to account for spatial dependence (Aing et al. 2011, Mordecai et al. 2011), and to address false positives (Royle and Link 2006, Chambert et al. 2018). In addition, identifying different types of vocalizations for each species can further refine the behavior targeted (e.g., calls unique to breeding, sex, or age classes) (Reid et al. 2022, McGinn et al. 2023). For example, if the interest is in understanding shifts in breeding, the proportion of nighttime courtship calls could be used.

In summary, we developed a novel multiscale occupancy model to estimate intensity of habitat use with passive acoustic data. The model estimates multiple metrics to compare sites where absence is rare over long timescales, is flexible in how site closure is defined to estimate detection probability, and incorporates vocal activity rate in state and detection models as a proxy for group size. Our work illustrates how use intensity and vocal activity rate can provide nuanced understanding of habitat use to inform conservation decision-making of social, mobile species.

## ACKNOWLEDGMENTS

We thank the field technicians who conducted surveys for Pinyon Jays and African forest elephants. We thank the *Ministère de la Recherche Scientifique et de l’Innovation Technique* and the *Institute National de Recherche Forestiere* of the Government of Rep. of the Congo for their permission to carry out this research as part of the work plan of the Nouabalé-Ndoki Foundation. We thank the Wildlife Conservation Society, and particularly Terry Brnic and Vittoria Estienne, for their invaluable collaborative support. We thank Dr. Mya Thompson for kindly providing data to be used in this study. The U.S. Fish and Wildlife Service, U.S. Forest Service, Arizona Game and Fish Department, Bureau of Land Management, Born Free Foundation, and K. Lisa Yang provided crucial financial support for this work.

## AUTHOR CONTRIBUTIONS

**Meghan A. Beatty**: Conceptualization; Data curation; Formal analysis; Methodology; Writing – original draft; Writing – review and editing; Visualization; Project administration. **John D. Boone**: Investigation; Writing – review and editing; Project administration; Funding acquisition. **Kelly Colegrove**: Investigation; Writing – review and editing; Project administration. **Bobbi J. Estabrook**: Investigation; Writing – review and editing; Project administration. **Daniela Hedwig**: Investigation; Writing – review and editing; Project administration; Funding acquisition. **Sarah C. Sawyer**: Conceptualization; Investigation; Writing – review and editing; Project administration; Funding acquisition. **Valerie Stein Foster**: Conceptualization; Investigation; Writing – review and editing; Project administration; Funding acquisition. **Connor M. Wood**: Conceptualization; Methodology; Writing – review and editing; Project administration; Funding acquisition.

## CONFLICT OF INTEREST STATEMENT

The authors declare that they have no known competing financial interests or personal relationships that could have appeared to influence the work reported in this paper.

## OPEN RESEARCH STATEMENT

Data and code are available at figshare: https://doi.org/10.6084/m9.figshare.33000212

## Notes

https://doi.org/10.6084/m9.figshare.33000212

### Competing Interest Statement

The authors have declared no competing interest.

## REFERENCES

1. Aing, C., S. Halls, K. Oken, R. Dobrow, and J. Fieberg. 2011. A Bayesian hierarchical occupancy model for track surveys conducted in a series of linear, spatially correlated, sites. Journal of Applied Ecology 48:1508–1517.

2. Balda, R. P., and G. C. Bateman. 1971. Flocking and annual cycle of the Piñon Jay, Gymnorhinus cyanocephalus. The Condor 73:287–302.

3. Blake, S. 2002. The ecology of forest elephant distribution and its implications for conservation. University of Edinburgh.

4. Blake, S., S. L. Deem, S. Strindberg, F. Maisels, L. Momont, I.-B. Isia, I. Douglas-Hamilton, W. B. Karesh, and M. D. Kock. 2008. Roadless wilderness area determines forest elephant movements in the Congo basin. PLOS ONE 3:e3546.

5. Blake, S., and J. M. Fay. 1997. Seed production by Gilbertiodendron dewevrei in the Nouabalé- Ndoki National Park, Congo, and its implications for large mammals. Journal of Tropical Ecology 13:885–891.

6. Boone, J. D., C. Witt, and E. M. Ammon. 2021. Behavior-specific occurrence patterns of Pinyon Jays (Gymnorhinus cyanocephalus) in three Great Basin study areas and significance for pinyon-juniper woodland management. PLOS ONE 16:e0237621.

7. Bunkley, J. P., C. J. W. McClure, N. J. Kleist, C. D. Francis, and J. R. Barber. 2015. Anthropogenic noise alters bat activity levels and echolocation calls. Global Ecology and Conservation 3:62–71.

8. Chambert, T., J. H. Waddle, D. A. W. Miller, S. C. Walls, and J. D. Nichols. 2018. A new framework for analysing automated acoustic species detection data: Occupancy estimation and optimization of recordings post-processing. Methods in Ecology and Evolution 9:560–570.

9. DiRenzo, G. V., D. A. W. Miller, and E. H. C. Grant. 2022. Ignoring species availability biases occupancy estimates in single-scale occupancy models. Methods in Ecology and Evolution 13:1790–1804.

10. Elith, J., and J. R. Leathwick. 2009. Species distribution models: Ecological explanation and prediction across space and time. Annual Review of Ecology, Evolution, and Systematics 40:677–697.

11. Emmet, R. L., R. A. Long, and B. Gardner. 2021. Modeling multi-scale occupancy for monitoring rare and highly mobile species. Ecosphere 12:e03637.

12. Erickson-Harris, G., C. M. Wood, and K. M. Brunk. 2025. A Simple, Quantitative Determination of the Appropriate Duration of Site Closure to Improve Occupancy Modelling for Nomadic Species. Diversity and Distributions 31:e70011.

13. Estrada, A., and B. Arroyo. 2012. Occurrence vs abundance models: Differences between species with varying aggregation patterns. Biological Conservation 152:37–45.

14. Fernandez, M. S. A., C. Vignal, and H. A. Soula. 2017. Impact of group size and social composition on group vocal activity and acoustic network in a social songbird. Animal Behaviour 127:163–178.

15. Fishlock, V., and P. C. Lee. 2013. Forest elephants: fission–fusion and social arenas. Animal Behaviour 85:357–363.

16. Gaynor, K. M., C. E. Hojnowski, N. H. Carter, and J. S. Brashares. 2018. The influence of human disturbance on wildlife nocturnality. Science 360:1232–1235.

17. Gil, D., M. Honarmand, J. Pascual, E. Pérez-Mena, and C. Macías Garcia. 2015. Birds living near airports advance their dawn chorus and reduce overlap with aircraft noise. Behavioral Ecology 26:435–443.

18. Green, A. W., D. C. Pavlacky Jr., and T. L. George. 2019. A dynamic multi-scale occupancy model to estimate temporal dynamics and hierarchical habitat use for nomadic species. Ecology and Evolution 9:793–803.

19. Gustafson, M. L., K. McGinn, J. A. Heys, S. C. Sawyer, and C. M. Wood. 2025. Rapid, adaptive monitoring of a declining species. Biological Conservation 311:111442.

20. Hayes, D. B., and M. J. Monfils. 2015. Occupancy modeling of bird point counts: Implications of mobile animals. The Journal of Wildlife Management 79:1361–1368.

21. Hedwig, D., and A. Kohlberg. 2024. Call combination in African forest elephants Loxodonta cyclotis. PLOS ONE 19:e0299656.

22. Hedwig, D., J. Poole, and P. Granli. 2021. Does social complexity drive vocal complexity? Insights from the two African elephant species. Animals 11:3071.

23. Hutschenreiter, A., E. Andresen, M. Briseño-Jaramillo, A. Torres-Araneda, E. Pinel-Ramos, J. Baier, and F. Aureli. 2024. How to count bird calls? Vocal activity indices may provide different insights into bird abundance and behaviour depending on species traits. Methods in Ecology and Evolution 15:1071–1083.

24. Johnson, K., and R. P. Balda. 2020. Pinyon Jay (Gymnorhinus cyanocephalus), version 2.0. Birds of the World.

25. Johnson, K., T. B. Neville, J. W. Smith, and M. W. Horner. 2016. Home range- and colony-scale habitat models for Pinyon Jays in piñon-juniper woodlands of New Mexico, USA. Avian Conservation and Ecology 11:art6.

26. Kahl, S., C. M. Wood, M. Eibl, and H. Klinck. 2021. BirdNET: A deep learning solution for avian diversity monitoring. Ecological Informatics 61:101236.

27. Keen, S. C., Y. Shiu, P. H. Wrege, and E. D. Rowland. 2017. Automated detection of low- frequency rumbles of forest elephants: A critical tool for their conservation. The Journal of the Acoustical Society of America 141:2715–2726.

28. Kendall, W. L., J. E. Hines, J. D. Nichols, and E. H. C. Grant. 2013. Relaxing the closure assumption in occupancy models: staggered arrival and departure times. Ecology 94:610– 617.

29. MacKenzie, D. I. 2017. Occupancy estimation and modeling: inferring patterns and dynamics of species occurrence. Second edition. Academic Press, London.

30. Marques, T. A., L. Thomas, S. W. Martin, D. K. Mellinger, J. A. Ward, D. J. Moretti, D. Harris, and P. L. Tyack. 2013. Estimating animal population density using passive acoustics. Biological Reviews 88:287–309.

31. Martel, C. M., M. Sutter, R. M. Dorazio, and A. P. Kinziger. 2021. Using environmental DNA and occupancy modelling to estimate rangewide metapopulation dynamics. Molecular Ecology 30:3340–3354.

32. Marzluff, J. M., and R. P. Balda. 1992. The Pinyon Jay: Behavioral Ecology of a Colonial and Cooperative Corvid. T. & A. D. Poyser, London, UK.

33. McGinn, K., S. Kahl, M. Z. Peery, H. Klinck, and C. M. Wood. 2023. Feature embeddings from the BirdNET algorithm provide insights into avian ecology. Ecological Informatics 74:101995.

34. Meier, A. C., S. Bourgeois, E. Adams, H. Bikang, L. Jasperse-Sjolander, M. Lewis, J. Masseloux, D. J. Morin, and J. R. Poulsen. 2023. Fruit availability and human disturbance influence forest elephant group size. Animal Behaviour 203:171–182.

35. Mordecai, R. S., B. J. Mattsson, C. J. Tzilkowski, and R. J. Cooper. 2011. Addressing challenges when studying mobile or episodic species: hierarchical Bayes estimation of occupancy and use. Journal of Applied Ecology 48:56–66.

36. Morgan, B. J., and P. C. Lee. 2007. Forest elephant group composition, frugivory and coastal use in the Réserve de Faune du Petit Loango, Gabon. African Journal of Ecology 45:519– 526.

37. Nandintsetseg, D., C. Bracis, K. A. Olson, K. Böhning-Gaese, J. M. Calabrese, B. Chimeddorj, W. F. Fagan, C. H. Fleming, M. Heiner, P. Kaczensky, P. Leimgruber, D. Munkhnast, T. Stratmann, and T. Mueller. 2019. Challenges in the conservation of wide-ranging nomadic species. Journal of Applied Ecology 56:1916–1926.

38. Navine, A. K., R. J. Camp, M. J. Weldy, T. Denton, and P. J. Hart. 2024. Counting the chorus: A bioacoustic indicator of population density 169:112930.

39. Nichols, J. D., L. L. Bailey, A. F. O’Connell Jr., N. W. Talancy, E. H. Campbell Grant, A. T. Gilbert, E. M. Annand, T. P. Husband, and J. E. Hines. 2008. Multi-scale occupancy estimation and modelling using multiple detection methods. Journal of Applied Ecology 45:1321–1329.

40. Pérez-Granados, C. G. Bota, D. Giralt, A. Barrero, J. Gómez-Catasús, D. Bustillo-De La Rosa, and J. Traba. 2019. Vocal activity rate index: a useful method to infer terrestrial bird abundance with acoustic monitoring. Ibis 161:901–907.

41. Pérez-Granados, C., and J. Traba. 2021. Estimating bird density using passive acoustic monitoring: a review of methods and suggestions for further research. Ibis 163:765–783.

42. Poole, J. H. 2011. Behavioral contexts of elephant acoustic communication. Pages 125–161 The Amboseli elephants: a long-term perspective on a long-lived mammal. The University of Chicago Press.

43. Reid, D. S., C. M. Wood, S. A. Whitmore, W. J. Berigan, H. A. Kramer, N. F. Kryshak, J. J. Keane, S. C. Sawyer, R. J. Gutiérrez, H. Klinck, and M. Z. Peery. 2022. Breeding status shapes territoriality and vocalization patterns in spotted owls. Journal of Avian Biology 2022:e02952.

44. Rota, C. T., R. J. Fletcher Jr, R. M. Dorazio, and M. G. Betts. 2009. Occupancy estimation and the closure assumption. Journal of Applied Ecology 46:1173–1181.

45. Royle, J. A., and W. A. Link. 2006. Generalized site occupancy models allowing for false positive and false negative errors. Ecology 87:835–841.

46. Royle, J. A., and J. D. Nichols. 2003. Estimating abundance from repeated presence–absence data or point counts. Ecology 84:777–790.

47. Sawyer, H., M. J. Kauffman, and R. M. Nielson. 2009. Influence of well pad activity on winter habitat selection patterns of mule deer. The Journal of Wildlife Management 73:1052– 1061.

48. Shepta, E., B. A. Murry, C. T. Rota, L. C. Gigliotti, and C. C. Arantes. 2026. A dynamic multi- scale occupancy model to estimate trends in habitat use in spatially and temporally complex systems. Methods in Ecology and Evolution 17:914–928.

49. Sugai, L. S. M., T. S. F. Silva, J. W. Ribeiro Jr, and D. Llusia. 2019. Terrestrial passive acoustic monitoring: Review and perspectives. BioScience 69:15–25.

50. Swider, C. R. 2023. Acoustic behavior, poaching risk, and habitat use in African forest elephants (Loxodonta cyclotis): Insights from passive acoustic monitoring. Syracuse University.

51. Teitelbaum, C. S., and T. Mueller. 2019. Beyond migration: Causes and consequences of nomadic animal movements. Trends in Ecology & Evolution 34:569–581.

52. Thompson, M. E., S. J. Schwager, K. B. Payne, and A. K. Turkalo. 2010. Acoustic estimation of wildlife abundance: Methodology for vocal mammals in forested habitats. African Journal of Ecology 48:654–661.

53. Turkalo, A. K. 2013. Estimating forest elephant age. African Journal of Ecology 51:501–505.

54. Turkalo, A. K., P. H. Wrege, and G. Wittemyer. 2013. Long-term monitoring of dzanga bai forest elephants: Forest clearing use patterns. PLoS ONE 8:1–13.

55. Valente, J. J., V. Jirinec, and M. Leu. 2024. Thinking beyond the closure assumption: Designing surveys for estimating biological truth with occupancy models. Methods in Ecology and Evolution 15:2289–2300.

56. Van Lanen, N. J., A. P. Monroe, and C. L. Aldridge. 2023. A hidden cost of single species management: Habitat-relationships reveal potential negative effects of conifer removal on a non-target species. Biological Conservation 280:109959.

57. Van Lanen, N. J., A. P. Monroe, and C. L. Aldridge. 2024. Despite regional variation, Gymnorhinus cyanocephalus (Pinyon Jay) densities generally increase with local pinyon– juniper cover and heterogeneous ground cover. Ornithological Applications 126:duae036.

58. Verahrami, A., C. Swider, F. Bien-Dorvillion Bambi, P. Jackel Ferdy Malonga, O. Jared Samba, D. Hedwig, and S. Bombaci. 2025. Forest elephants modulate their behaviour to adapt to sounds of danger. Philosophical Transactions of the Royal Society B: Biological Sciences 380:20240051.

59. Wood, C. M., H. Klinck, M. Gustafson, J. J. Keane, S. C. Sawyer, R. J. Gutiérrez, and M. Z. Peery. 2021. Using the ecological significance of animal vocalizations to improve inference in acoustic monitoring programs. Conservation Biology 35:336–345.

60. Wrege, P. H., E. D. Rowland, B. G. Thompson, and N. Batruch. 2010. Use of acoustic tools to reveal otherwise cryptic responses of forest elephants to oil exploration. Conservation Biology 24:1578–1585.

