## Appendix S1 for "A multiscale occupancy model to estimate intensity of habitat use for social, mobile species with passive acoustic data"

#### A multiscale occupancy model to estimate intensity of habitat use for social, mobile species with passive acoustic data


Meghan A. Beatty[1,2]*, Kelly Colegrove[3], Bobbi J. Estabrook[1,2], John D. Boone[3], Daniela Hedwig[1,2], Valerie Stein Foster[4], Sarah C. Sawyer[5], Connor M. Wood[1,2]

[1]Cornell K. Lisa Yang Center for Conservation Bioacoustics, Cornell University, Ithaca, New York, USA

[2]Cornell Lab of Ornithology, Cornell University, Ithaca, New York, USA

[3]Great Basin Bird Observatory, Reno, Nevada, USA

[4]U.S. Forest Service, Natural Resources, Flagstaff, Arizona USA

[5]U.S. Forest Service, Natural Resources, Vacaville, California, USA

### Details on case studies

#### Pinyon Jays

##### *Study species*

The Pinyon Jay is a social corvid species of conservation concern that inhabits pinyon-juniper and other coniferous woodlands across the Intermountain West region of the United States and northern Baja California, Mexico, especially the lower elevational ecotones between the woodland and surrounding grasslands or shrublands (Boone et al 2021, Johnson and Balda 2020). The Pinyon Jay (hereafter: jay) is named and best known for its mutualistic relationship with pinyon pines (*Pinus edulis, P. monphylla*), which are the primary food source throughout most of the jay’s range. The jay is morphologically specialized to retrieve, transport, and cache large numbers of pinyon pine seeds and facilitates long-distance dispersal of uncollected cached seeds (Balda and Bateman 1971, Johnson and Balda 2020). Home ranges are relatively large, with flocks occupying thousands of hectares across the landscape depending on season and resource availability. Flocks regularly travel several km each day to forage and cache seeds. However, jays often use only distinct parts of their home range for a given behavior and sometimes disregard the areas in between (Boone et al. 2021). Flocks of up to several hundred jays will nest and roost colonially and engage in group foraging and caching, resulting in a “clumped” distribution on the landscape (Balda and Bateman 1971, Marzluff and Balda 1992, Johnson and Balda 2020). The Pinyon Jay is listed as Vulnerable under the IUCN Red List (BirdLife International 2020) and is currently under review for listing under the Endangered Species Act in the United States due to long-term, steep declines across its range (Boone et al. 2018, Defenders of Wildlife 2022).

##### *Processing acoustic surveys*

We deployed 49 autonomous recording units (ARUs; SwiftOne recorder, Cornell K. Lisa Yang Center for Conservation Bioacoustics) between August-October 2024 and February-June 2025 in Nevada, Arizona, New Mexico, and California, USA in plots where human-observer counts occurred (Figure S1a). We extracted jay predictions from the raw acoustic data using the BirdNET algorithm (v2.4; freely available at: https://github.com/kahst/BirdNET-Analyzer) (Kahl et al. 2021). BirdNET is a Convolutional Neural Network that identifies target vocalizations in input audio that has been visualized in a spectrogram. BirdNET divides input audio into 3-sec snippets and assigns each snippet a unitless “confidence score” that quantifies the algorithm’s confidence that a given sound event class is present in that snippet.

We analyzed our entire 21,189-hr dataset and then manually validated 225 randomly selected jay predictions (225 between scores of 0.1 and 1.0 and 151 between 0.85 and 1.0) to estimate recall and precision and to derive a probabilistic relationship between prediction score and prediction outcome. We used logistic regression to determine that all detections with a BirdNET confidence score $\geq 0.337$ would have a $\geq 0.90$ probability of being a true positive (for detailed methods see Wood & Kahl, 2024) (Figure S2). At this threshold, when applied to the validation data, recall was 0.90 (i.e., only 10% of true positives were missed) and precision was 0.99 (i.e., only one false positive was included). We then applied that threshold to our entire dataset, which yielded 100,653 putative jay observations. Given the combination of extremely high precision (i.e., false positives were quite rare) and high recall (i.e., false negatives were also rare) we treated our dataset as robust.

##### *Environmental covariates*

We selected pinyon-juniper cover as a predictor for jay use intensity metrics because pinyon-juniper woodlands are used for both jay foraging and nesting (Marzluff and Balda 1992).

We calculated pinyon-juniper cover using the Rangeland Analysis Platform (RAP) products (Jones et al. 2018, Brown and Harrison 2026). We created a 300 m radius buffer around each ARU location and calculated the mean percent pinyon-juniper cover per 10-m pixel inside the buffer using the “sf” package (Pebesma et al. 2026) in R (R Core Team 2025). We used 300 m because the ARU recording radius was expected to be ~300 m for jays in an open environment (unpublished data, J. Ballard). Mean pinyon-juniper cover in our study ranged between 0.2 and 34.3% within 300 m of the ARU ($\bar{x} = 14.8\% \pm 9.8$ SD). Daily maximum surface temperature was estimated using the nasapower R package (Sparks et al. 2026)

#### *Human observer count surveys*

We calculated the number of jays associated with each ARU using counts of jays collected in standardized human observer count surveys (hereafter: observer surveys). Observer surveys were conducted in 49 - 2.5 $km^2$ plots that also contained an ARU. Each plot was surveyed 1-3 times and surveys were a minimum of 2.5 hours, with surveys typically lasting 3-4 hours. One trained observer surveyed plots using a walking area search approach that required surveyors to get within 1 km of every location within the plot, though 0.5 km was recommended. The observer stopped frequently to listen and visually scan for jays. When a jay was detected, either visually or aurally, the observer marked a GPS point of the individual or group’s location and estimated the number of jays present. The exact number of jays was recorded where possible, but for larger groups (>10 individuals), or for jays detected aurally, an estimate was used. The observer recorded a new count and GPS point if a new behavior was observed (e.g., foraging vs perching), if a different point of view revealed a different number of birds, or if a new group was observed (at the observer’s discretion based on timing and location of the observation). This method resulted in the potential for each survey to include multiple observations of several distinct groups within a single plot that opportunistically overlapped with the ARU recording radius (see *Pairing count and vocal activity rate data*). Further details on the survey protocol can be found in the Landscape Applications Survey Protocol (Boone et al. 2023).

##### *Pairing count and vocal activity rate data*

We used 32 sites with data from both an observer survey and an ARU to test the relationship between the number of jays counted by human observers and vocal activity rate calculated via PAM. We calculated the per-site vocal activity rate as the maximum number of jay detections within a 1-hr sub-survey. To maximize the spatial and temporal overlap between the human- and PAM-based survey effort, we only included observer surveys that had at least one observation within 500 m of an ARU and limited ARU recordings to those that had at least one recording day within three days of a count survey. Human observers could move around the 2.5 $km^2$ plot to count jays, but the ARU detection radius was only ~300 m. Therefore, during the day of the observer survey, a Pinyon Jay flock may not have passed within an ARU’s detection range even if the flock was counted by observers in the same plot. However, if a flock was associated with the environment in which the ARU was placed, it is likely that the flock would move within the detection range of the ARU within the days shortly before or after the human observer survey. We therefore calculated vocal activity rate across the three recording days that were closest to the observer survey and met the above criteria.

We used the observer surveys to obtain a maximum number of jays detected per plot. We did not consider each observation within a survey to be a repeated count of the same latent number of individuals (i.e., as assumed in a typical abundance estimation framework for a closed population; Royle 2004). Observations within a survey were assumed to be of the same flock, but depending on the time of year, a large flock may divide into smaller “sub-flocks” throughout the day, resulting in dynamic flock abundance within the survey. This is especially common during the breeding season when family groups may split off to forage before returning to a colony or roost location. We therefore did not use counts to estimate abundance. Instead, we combined the maximum value for each distinct sub-flock (if more than one was observed) to get the maximum number of individuals per plot per survey. We then kept only the maximum count per plot across all surveys, resulting in one maximum count of jays for each plot (i.e., the group size). The maximum number of observer-based jay counts per plot ranged from 0 to 164 ($\bar{x}$ = 24.9 jays).

#### African forest elephants

##### *Study species*

The African forest elephant (*Loxodonta cyclotis*; hereafter: forest elephant) is a highly social, forest-adapted proboscidean that inhabits the dense tropical forests of Central and West Africa (Blake 2002, Turkalo 2013). As the smaller and more cryptic relative of the African savanna elephant, the forest elephant remains comparatively understudied due to the logistical challenges of observing individuals in closed-canopy habitats (e.g., Breuer and Fishlock 2015). Forest elephants are considered a keystone species, playing a critical ecological role through seed dispersal, forest regeneration, and the maintenance of forest structure (Campos-Arceiz and Blake 2011, Versavaud et al. 2025, Gupta et al. 2026). Forest elephant home ranges can span tens to hundreds of square kilometers (Blake et al. 2008). Their movements are shaped by resource availability, particularly the distribution of fruiting trees (Short 1981, 1983, White 1994, Blake and Inkamba-Nkulu 2004) and mineral deposits (Turkalo and Fay 1995, Vanleeuwe and Gautier-Hion 1998, Blake and Inkamba-Nkulu 2004, Turkalo et al. 2013), as well as human disturbance (Wrege et al. 2024, Verahrami et al. 2025). Average group size in a forest environment is 5 individuals (range from 1 to 10; Meier et al. 2023), but individuals can aggregate in unusually high numbers at forest clearings, or “bais,” which function as important social and ecological hubs (Turkalo et al. 2013, Fishlock and Lee 2013). Forest elephants rely heavily on low-frequency vocalizations, or rumbles, to maintain contact and coordinate relationships (Payne 2003, Hedwig et al. 2018). Populations have declined dramatically in recent decades due to poaching and habitat loss, leading to their classification as Critically Endangered on the IUCN Red List (Maisels et al. 2013, IUCN 2021).

##### *Passive acoustic surveys used for use intensity*

The acoustic data used to calculate use intensity metrics and the acoustic data paired with human-observer surveys were collected at different locations as part of two separate PAM projects for African forest elephants. Acoustic data used to calculate elephant use intensity metrics were collected as part of an ongoing landscape-scale PAM array consisting of 50 ARUs (Swift Recorder; Cornell K. Lisa Yang Center for Conservation Bioacoustics), deployed across approximately 1,250 $km^2$ of Nouabalé-Ndoki National Park in the Republic of the Congo and adjacent forests managed by the Congolaise Industrielle des Bois (CIB) (Figure S1b). We used acoustic data from two recording periods in the dry season (December – February) in 2022-2023 and 2023-2024. The ARUs recorded continuously at an 8 kHz sampling rate and 16-bit resolution. Their spatial arrangement was designed to minimize overlap in detections, such that individual elephant calls were typically recorded by a single unit (see Wrege et al. 2024).

Forest elephant rumbles were extracted from the continuous recordings using a feature-based automated detector (Keen et al. 2017). To ensure data quality, all detections were subsequently checked by visually inspecting spectrograms in Raven Pro sound analysis software (Cornell K. Lisa Yang Center for Conservation Bioacoustics), allowing false positives to be discarded and true detections to be confirmed. This verification step was conducted for three randomly selected days each week.

##### *Environmental covariates*

We selected distance to the nearest mainstem river as a predictor for forest elephant use intensity metrics because rivers may be both an important and risky resource for elephants. During the dry season, forest elephants may be more likely to stay near permanent water sources such as rivers (Mills et al. 2018), but risk of poaching may also be greater closer to rivers at this time (Swider et al., in review). Following the approach described in Swider et al. (in review), we calculated distance as the Euclidean distance (km) from each recording site to the nearest mainstem of either the Ndoki or Goualougo Rivers. River distances were derived in a GIS framework using QGIS software (QGIS 2026) based on digitized watercourse layers generated through manual delineation of digital elevation models and validated with field-based GPS mapping conducted during maintenance of the acoustic array. Distances between ARUs and the nearest mainstem river ranged from 0.70 to 15.59 km ($\bar{x}$ = 6.16 km ± 4.16 SD). Daily maximum surface temperature was estimated using the nasapower R package (Sparks et al. 2026)

##### *Passive acoustic surveys associated with count surveys*

Acoustic data used to calculate forest elephant vocal activity rate paired with count data were collected during the dry season of January–March 2002 in the Dzanga Bai forest clearing in the Dzanga-Sangha Protected Areas in the Central African Republic. The clearing is a 250 x 500 m mineral-rich forest clearing which attracts elephants and other large mammals. Acoustic data were collected using an array of ARUs sensitive to low-frequency elephant calls (5 Hz – at least 500 Hz) deployed in trees surrounding the clearing (see Thompson et al. 2010 for details).

Acoustic data were divided into 20-min sampling periods, including the 10 min before and 10 min after the start of each human observer count (see below). Vocal activity rate was therefore the number of calls detected per 20-minute sampling period. We use the same dataset for forest elephants as analyzed in Thompson et al. (2010) with several important differences: we used only the maximum count of elephants per day, we included elephant counts that were paired with zero elephant calls, and we fit a Poisson log-normal model rather than using linear regression.

Acoustic data were processed using methods described in Thompson et al. (2010). Low-frequency forest elephant calls (rumbles) from multi-channel audio files were identified using spectrograms (1.95 Hz frequency resolution, 0.256 s time resolution) in the Extensible Bioacoustics Tool (XBAT) (Figueroa and Robbins 2008). Elephant rumbles were classified as signals between 2 and 10 s in duration showing harmonic structure between 5 and 250 Hz or, when no harmonic structure was present, as tonal signals falling below 50 Hz (Payne et al. 2003). Overlapping rumbles were counted separately. The acoustic array was used to locate the source of rumbles and thus calls were limited to those identified as inside the clearing.

##### *Human observer count surveys*

Counts of forest elephants were conducted at the Dzanga clearing concurrently with the passive acoustic surveys described above. Observers counted elephants on the clearing every 30 min during daylight hours from a 10 m-high observation platform (see Thompson et al. 2010 for details). Maximum elephant count per observer survey ranged from 4 to 85 ($\bar{x}$ = 36.2 elephants).

##### *Pairing count and vocal activity rate data*

We used 61 paired observer and passive acoustic surveys to test the relationship between the number of forest elephants and the number of elephant calls detected per sampling period.

We only included observations that were part of a complete, 20-min recording. To increase independence between observations, which all occurred at the same site, we only included the maximum elephant count per day.

#### Model implementation

We ran three chains for 350,000 Markov chain Monte Carlo (MCMC) iterations and thinned chains by 300 after a burn-in of 50,000. We assessed model convergence using the Gelman-Rubin statistic. All R-hat values for parameters were $< 1.1$, indicating successful convergence (Gelman and Hill 2007). We fit models using JAGS version 4.3.1 (Plummer 2003) with the R package jagsUI (Kellner and Meredith 2024) in R version 4.5.1 (R Core Team 2025).

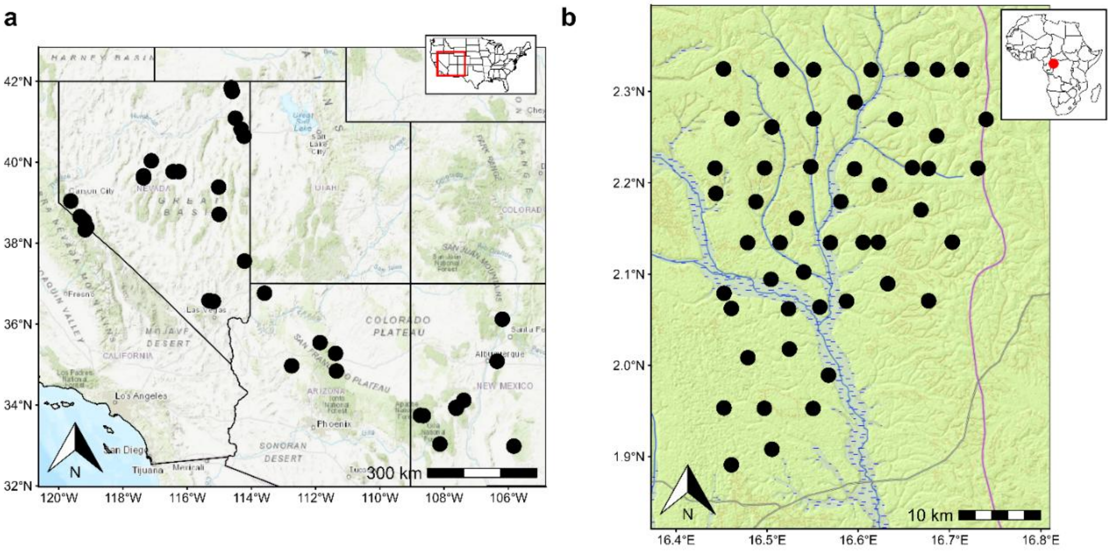


**Figure S1.** The locations of the autonomous recording units targeted for monitoring a) Pinyon Jays in the southwestern United States and b) African forest elephants in Nouabalé-Ndoki National Park in the Republic of the Congo.

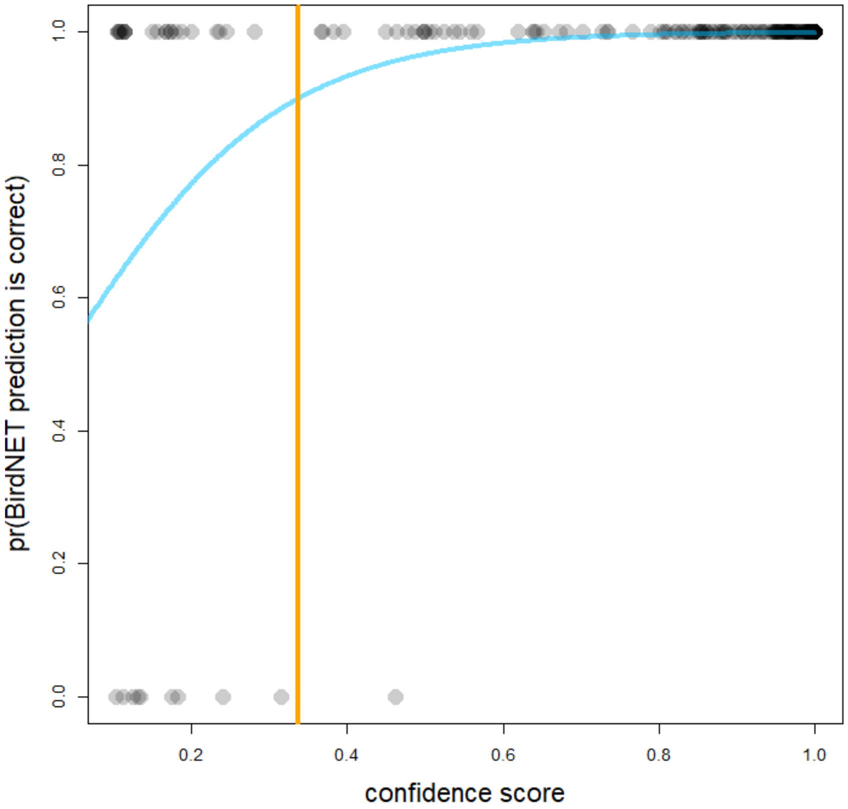


**Figure S2.** We used logistic regression to determine the relationship between manually validated Pinyon Jay observations and the confidence score assigned by the BirdNET analyzer. The gray dots are the observations and the blue line is the fit relationship. We determined that all observations with a BirdNET confidence score ≥0.337 (denoted by the orange vertical bar) would have a ≥0.90 probability of being a true positive.

### REFERENCES


Balda, R. P., and G. C. Bateman. 1971. Flocking and annual cycle of the Piñon Jay, Gymnorhinus cyanocephalus. The Condor 73:287–302.

BirdLife International. 2020. Gymnorhinus cyanocephalus. The IUCN Red List of Threatened Species 2020.

Blake, S. 2002. The ecology of forest elephant distribution and its implications for conservation. University of Edinburgh.

Blake, S., S. L. Deem, S. Strindberg, F. Maisels, L. Momont, I.-B. Isia, I. Douglas-Hamilton, W. B. Karesh, and M. D. Kock. 2008. Roadless wilderness area determines forest elephant movements in the Congo basin. PLOS ONE 3:e3546.

Blake, Stephen., and Clement. Inkamba-Nkulu. 2004. Fruit, minerals, and forest elephant trails: Do all roads lead to Rome? Biotropica 36:392–401.

Boone, J. D., E. Ammon, and K. Johnson. 2018. Long-term declines in the Pinyon Jay and management implications for piñon–juniper woodlands. Pages 190–197 *in* W. D. Shuford, R. E. Gill, and C. M. Handel, editors. Trends and Traditions: Avifaunal Change in Western North America. Western Field Ornithologists.

Boone, J. D., S. G. Somershoe, E. M. Ammon, C. Borgman, R. Chi, E. Duvuvuei, S. Gibson, K. Johnson, E. Juarez, E. Masters, R. Norvell, and L. Rossi. 2023. Pinyon Jay Survey Protocol for Landscape Applications. Page 26. Partners in Flight Western Working Group.

Breuer, T., and V. Fishlock, editors. 2015. Studying Forest Elephants. Neuer Sportverlag.

Brown, A., and G. Harrison. 2026, January 30. rapr: Interface to “Rangeland Analysis Platform” (RAP) Products.

Campos-Arceiz, A., and S. Blake. 2011. Megagardeners of the forest – the role of elephants in seed dispersal. Acta Oecologica 37:542–553.

Defenders of Wildlife. 2022. Petition to List the Pinyon Jay (Gymnorhinus cyanocephalus) as Endangered or Threatened under the Endangered Species Act.

Figueroa, H., and M. Robbins. 2008. XBAT: an open-source extensible platform for bioacoustic research and monitoring. Computational bioacoustics for assessing biodiversity:143–155.

Fishlock, V., and P. C. Lee. 2013. Forest elephants: fission–fusion and social arenas. Animal Behaviour 85:357–363.

Gelman, A., and J. Hill. 2007. Data analysis using regression and multilevel/hierarchical models. Cambridge University Press, Cambridge.

Gobush, K. . S., C. T. T. Edwards, F. Maisels, G. Wittemyer, D. Balfour, and R. D. Taylor. 2021. Loxodonta cyclotis. The IUCN Red List of Threatened Species 2021.

Gupta, A., C. DeSisto, D. M. Iponga, A. Ngomanda, V. Maicher, H. Malinowski, and J. R. Poulsen. 2026. Size-based effects of anthropogenic pressures and elephant activity on tropical forest carbon stocks. Global Ecology and Biogeography 35:e70207.

Hedwig, D., M. DeBellis, and P. H. Wrege. 2018. Not so far: attenuation of low-frequency vocalizations in a rainforest environment suggests limited acoustic mediation of social interaction in African forest elephants. Behavioral Ecology and Sociobiology 72:33.

Johnson, K., and R. P. Balda. 2020. Pinyon Jay (Gymnorhinus cyanocephalus), version 2.0. Birds of the World.

Jones, M. O., B. W. Allred, D. E. Naugle, J. D. Maestas, P. Donnelly, L. J. Metz, J. Karl, R. Smith, B. Bestelmeyer, C. Boyd, J. D. Kerby, and J. D. McIver. 2018. Innovation in rangeland monitoring: annual, 30 m, plant functional type percent cover maps for U.S. rangelands, 1984–2017. Ecosphere 9:e02430.

Kahl, S., C. M. Wood, M. Eibl, and H. Klinck. 2021. BirdNET: A deep learning solution for avian diversity monitoring. Ecological Informatics 61:101236.

Keen, S. C., Y. Shiu, P. H. Wrege, and E. D. Rowland. 2017. Automated detection of low-frequency rumbles of forest elephants: A critical tool for their conservation. The Journal of the Acoustical Society of America 141:2715–2726.

Kellner, K., and M. Meredith. 2024, January 30. jagsUI: A wrapper around “rjags” to streamline “JAGS” analyses.

Maisels, F., S. Strindberg, S. Blake, G. Wittemyer, J. Hart, E. A. Williamson, R. Aba’a, G. Abitsi, R. D. Ambahe, F. Amsini, P. C. Bakabana, T. C. Hicks, R. E. Bayogo, M. Bechem, R. L. Beyers, A. N. Bezangoye, P. Boundja, N. Bout, M. E. Akou, L. B. Bene, B. Fosso, E. Greengrass, F. Grossmann, C. Ikamba-Nkulu, O. Ilambu, B.-I. Inogwabini, F. Iyenguet, F. Kiminou, M. Kokangoye, D. Kujirakwinja, S. Latour, I. Liengola, Q. Mackaya, J. Madidi, B. Madzoke, C. Makoumbou, G.-A. Malanda, R. Malonga, O. Mbani, V. A. Mbendzo, E. Ambassa, A. Ekinde, Y. Mihindou, B. J. Morgan, P. Motsaba, G. Moukala, A. Mounguengui, B. S. Mowawa, C. Ndzai, S. Nixon, P. Nkumu, F. Nzolani, L. Pintea, A. Plumptre, H. Rainey, B. B. de Semboli, A. Serckx, E. Stokes, A. Turkalo, H. Vanleeuwe, A. Vosper, and Y. Warren. 2013. Devastating decline of forest elephants in central Africa. PLOS ONE 8:e59469.

Makowski, D., M. S. Ben-Shachar, S. H. A. Chen, and D. Lüdecke. 2019. Indices of Effect Existence and Significance in the Bayesian Framework. Frontiers in Psychology 10.

Marzluff, J. M., and R. P. Balda. 1992. The Pinyon Jay: Behavioral Ecology of a Colonial and Cooperative Corvid. T. & A. D. Poyser, London, UK.

Meier, A. C., S. Bourgeois, E. Adams, H. Bikang, L. Jasperse-Sjolander, M. Lewis, J. Masseloux, D. J. Morin, and J. R. Poulsen. 2023. Fruit availability and human disturbance influence forest elephant group size. Animal Behaviour 203:171–182.

Mills, E. C., J. R. Poulsen, J. M. Fay, P. Morkel, C. J. Clark, A. Meier, C. Beirne, and L. J. T. White. 2018. Forest elephant movement and habitat use in a tropical forest-grassland mosaic in Gabon. PLOS ONE 13:e0199387.

Payne, K. B., M. Thompson, and L. Kramer. 2003. Elephant calling patterns as indicators of group size and composition: the basis for an acoustic monitoring system. African Journal of Ecology 41:99–107.

Payne, K. 2003. Sources of Social Complexity in the Three Elephant Species. Pages 57–86 Animal Social Complexity. Harvard University Press.

Pebesma, E., R. Bivand, E. Racine, M. Sumner, I. Cook, T. Keitt, R. Lovelace, H. Wickham, J. Ooms, K. Müller, T. L. Pedersen, D. Baston, and D. Dunnington. 2026, February 24. sf: Simple Features for R.

Plummer, M. 2003. JAGS: A Program for Analysis of Bayesian Graphical Models using Gibbs Sampling. 3rd International Workshop on Distributed Statistical Computing (DSC 2003); Vienna, Austria 124.

QGIS. 2026. QGIS Geographic Information System. QGIS Association.

R Core Team. 2025. R: A language and environment for statistical computing. R Foundation for Statistical Computing, Vienna, Austria.

Royle, J. A. 2004. N-Mixture models for estimating population size from spatially replicated counts. Biometrics 60:108–115.

Short, J. 1981. Diet and feeding behaviour of the forest elephant. Mammalia 45:177–185.

Short, J. 1983. Density and seasonal movements of the forest elephant (Loxodonta africana cyclotis Matschie) in Bia National Park, Ghana. African Journal of Ecology 21:175–184.

Sparks, A. H., S. Chamberlain, H. Kavili, A. Boyer, F. Miguez, M. Salmon, P. D. Alderman, A. Blagotić, and G. Daróczi. 2026, June 2. nasapower: NASA POWER API Client.

Thompson, M. E., S. J. Schwager, K. B. Payne, and A. K. Turkalo. 2010. Acoustic estimation of wildlife abundance: Methodology for vocal mammals in forested habitats. African Journal of Ecology 48:654–661.

Turkalo, A. K. 2013. Estimating forest elephant age. African Journal of Ecology 51:501–505.

Turkalo, A. K., and J. M. Fay. 1995. Studying forest elephants by direct observation: Preliminary results from the Dzanga clearing, Central African Republic. Pachyderm 20:45–54.

Turkalo, A. K., P. H. Wrege, and G. Wittemyer. 2013. Long-term monitoring of dzanga bai forest elephants: Forest clearing use patterns. PLoS ONE 8:1–13.

Vanleeuwe, H., and A. Gautier-Hion. 1998. Forest elephant paths and movements at the Odzala National Park, Congo: The role of clearings and Marantaceae forests. African Journal of Ecology 36:174–182.

Verahrami, A., C. Swider, F. Bien-Dorvillion Bambi, P. Jackel Ferdy Malonga, O. Jared Samba, D. Hedwig, and S. Bombaci. 2025. Forest elephants modulate their behaviour to adapt to sounds of danger. Philosophical Transactions of the Royal Society B: Biological Sciences 380:20240051.

Versavaud, L., N. Giotto, P. Aczel, G. Michelin, and J.-F. Gerard. 2025. Giant gardeners of the forest: How African forest elephants (Loxodonta cyclotis) shape mammal biodiversity in the republic of Congo. African Journal of Ecology 63:e70043.

White, L. J. T. 1994. Sacoglottis gabinensis fruiting and the seasonal movements of elephants in the Lopé Reserve, Gabon. Journal of Tropical Ecology 10:121–125.

Wood, C. M., and S. Kahl. 2024. Guidelines for appropriate use of BirdNET scores and other detector outputs. Journal of Ornithology 165:777–782.

Wrege, P. H., F. B.-D. Bambi, P. J. F. Malonga, O. J. Samba, and T. Brncic. 2024. Early detection of human impacts using acoustic monitoring: An example with forest elephants. PLOS ONE 19:e0306932.
